# Genomic non-equivalence of eukaryotic taxonomic ranks: Protist genera span divergence associated with higher animal ranks

**DOI:** 10.64898/2026.12.17.774762

**Authors:** Yonas I. Tekle, Christon Jairus M. Racoma, Yixiang Zhang, Priya Patel

## Abstract

Taxonomic ranks provide a common framework for organizing eukaryotic diversity, but whether equivalent ranks encompass comparable genomic divergence remains unclear. Here, we quantified genome-scale nucleotide and amino-acid identity across 16,412 species-pair comparisons involving 443 species spanning chordates, invertebrates, protists, fungi, and plants. Equivalent taxonomic ranks encompassed markedly different levels of genomic divergence across these groups, a pattern retained after balancing for unequal representation of taxonomic contrasts. The disparity was particularly pronounced among protists. Using invertebrates as a reference because they provided continuous representation across taxonomic levels, we found that intrageneric protist divergence frequently overlapped genomic-identity ranges associated with substantially higher ranks. Among 324 protist comparisons, 85.2% overlapped the observed between-family range and 82.4% the between-order range, with 35.5% and 17.9% extending into the between-class and between-phylum ranges, respectively. These patterns persisted when reference intervals were restricted to their central 90%, were concordant between nucleotide- and amino-acid-based estimates, and were robust to alternative ortholog panels. Genomic identity also declined with evolutionary divergence time, although this relationship varied among taxonomic levels. Our findings reveal substantial genomic differentiation concealed within recognized protist genera and demonstrate that equivalent eukaryotic taxonomic ranks do not represent equivalent units of genomic divergence.

**Significance:** Taxonomic ranks such as genus, family, and order are widely used to organize and compare biodiversity, yet they do not necessarily represent comparable genomic divergence. Comparing genomic identity across 443 eukaryotic species, we demonstrate that equivalent ranks encompass markedly different levels of evolutionary differentiation. Strikingly, species within the same protist genus frequently exhibit genomic divergence overlapping that observed between animal families and orders, sometimes extending into ranges associated with classes and phyla. These findings reveal substantial evolutionary diversity concealed within familiar microbial-eukaryotic classifications and demonstrate why taxonomic rank alone may be an unreliable guide to genomic relatedness. Genome-scale comparisons provide a complementary framework for interpreting biodiversity and evolutionary diversity across Eukaryota.

## Introduction

Biological classification provides the hierarchical framework through which biodiversity is named, organized, and compared. Molecular phylogenetics and phylogenomics have substantially reshaped our understanding of eukaryotic evolutionary relationships, particularly among microbial lineages (1–4). Nevertheless, familiar categories such as genus, family, order, class, and phylum are categorical ranks rather than standardized measures of evolutionary divergence. Taxa assigned equivalent ranks can differ substantially in evolutionary age and other biological attributes (5, 6), prompting proposals to improve comparability among higher taxonomic categories through temporal standardization and temporal banding (5–7). Although these approaches address differences in evolutionary age, a related question remains less explored: Do equivalent taxonomic ranks across eukaryotic lineages encompass comparable amounts of genomic divergence?

Genome-scale sequence comparisons provide a quantitative means of addressing this question. In bacteria and archaea, average nucleotide identity (ANI) has become a widely used measure of genomic relatedness, with values near 95–96% corresponding broadly to species boundaries across many prokaryotic lineages (8, 9). Genome-based classification approaches have also sought to improve consistency among higher bacterial ranks by integrating phylogenomic relationships with quantitative evolutionary measures (10, 11). Eukaryotes, however, encompass diverse reproductive systems, population structures, genome architectures, and evolutionary histories. Consequently, genomic identity offers a potentially useful comparative measure, but a single identity threshold is unlikely to delimit equivalent taxonomic categories across such diverse lineages.

Hart, Moran, and Ochman recently quantified genome-wide coding-sequence divergence within recognized eukaryotic species and between closely related species using single-copy orthologous genes (12). Their analysis revealed relatively limited within-species divergence in most sampled eukaryotes but substantial variation in divergence between closely related species, providing no universal genomic threshold for eukaryotic species boundaries. These findings establish an important foundation for genome-scale comparisons across Eukaryota while leaving a broader question unresolved: how is genomic divergence distributed across established taxonomic ranks above the species level? In particular, it remains unclear whether genera, families, orders, and classes encompass comparable genomic distances across major eukaryotic lineages. Addressing this question is important because taxonomic ranks are routinely treated as comparable units in evolutionary and biodiversity research despite their potentially different genomic dimensions.

Microbial eukaryotes provide a particularly informative context for investigating this problem. Protists encompass extensive phylogenetic, ecological, and biological diversity, and molecular studies have repeatedly revealed evolutionary differentiation not readily apparent from morphology (1–4, 13). Morphological conservation, convergence, and discordance between phenotypic and molecular evolution can complicate the recognition and classification of microbial-eukaryotic diversity (13, 14). Environmental sequencing has further uncovered extensive previously unrecognized diversity across aquatic and terrestrial ecosystems (15–17). Yet genomic representation remains strongly uneven across Eukaryota, with animals, fungi, plants, and medically or economically prominent microbial taxa disproportionately represented in available databases (18, 19). These characteristics raise the possibility that recognized protist genera may encompass levels of genomic divergence that are not readily appreciated from their taxonomic designation alone.

Here, we investigate the genomic dimensions of eukaryotic taxonomic ranks using eukaryotic average nucleotide identity (eukANI) and eukaryotic average amino-acid identity (eukAAI), complementary measures of sequence identity across shared single-copy orthologous coding regions. Using 443 species spanning chordates, invertebrates, protists, fungi, and plants, we quantify genomic divergence across established taxonomic comparison levels and assess whether equivalent ranks encompass comparable genomic distances. We further examine intrageneric divergence across 13 protist genera relative to genomic-identity distributions associated with successive animal taxonomic levels, evaluate the consistency of these patterns across molecular measures and alternative ortholog panels, and investigate relationships between genomic identity and evolutionary divergence time. Rather than proposing genomic thresholds for taxonomic classification, our approach provides a common quantitative framework for evaluating the genomic differentiation represented by established eukaryotic taxonomic ranks.

## Materials and Methods

### Genome and taxon selection

We assembled a comparative dataset of annotated eukaryotic genomes obtained from the National Center for Biotechnology Information (NCBI) GenBank and RefSeq databases (20, 21). One annotated genome assembly per species was retained, together with its coding DNA sequences (CDSs) and predicted proteins. Where multiple assemblies were available, representatives were selected using NCBI-reported assembly status and quality information. Taxonomic assignments from genus through phylum followed NCBI Taxonomy, with standardized subphylum assignments additionally recorded for chordates. Taxa were selected to provide broad phylogenetic coverage and sufficient representation across taxonomic levels rather than proportional coverage of available genomes.

The final dataset comprised 443 species: 170 chordates, 139 invertebrates, 79 protists, 36 fungi, and 19 plants (SI Appendix, Table S1). These designations represent operational study groups rather than uniformly monophyletic categories. The protist sample comprised 13 genera spanning Amoebozoa, Euglenozoa, Percolozoa, Fornicata, Apicomplexa, and Oomycota. Protist comparisons were restricted to species within the same genus.

### Single-copy ortholog identification

Single-copy orthologs (SCOs) were identified using BUSCO v6.0.0 (22) or genus-level orthology inference with OrthoFinder v3.1.2 (23). For chordates, invertebrates, fungi, and plants, the most taxonomically specific applicable BUSCO lineage dataset was used for each species comparison. Only orthologs classified as complete and single copy in both genomes were retained.

For protists, SCOs were inferred independently within each genus using OrthoFinder. Orthogroups containing exactly one gene from every sampled species in a genus were retained, and the resulting genus-derived SCO panel was used for all interspecific comparisons within that genus.

Sensitivity to marker-panel composition was evaluated using the broad-eukaryotic BUSCO dataset eukaryota_odb10, comprising 255 conserved ortholog groups. Estimates obtained from this panel were compared with those from the corresponding primary lineage-specific or genus-derived panels. Dataset selection and ortholog-panel configurations are detailed in SI Appendix, Supplementary Materials and Methods.

### Coding-sequence alignment and genomic-identity estimation

CDSs corresponding to retained SCOs were quality-filtered and aligned using the codon-aware program MACSE v2.07 (24). Sequences and alignments were screened for invalid coding lengths, low nucleotide complexity, ambiguous nucleotides, frameshifts, stop codons, and insufficient comparable sequence. Detailed filtering thresholds and alignment parameters are provided in SI Appendix, Supplementary Materials and Methods.

Eukaryotic average nucleotide identity (eukANI) was calculated as the total number of identical nucleotide positions divided by the total number of comparable nucleotide positions across passing SCO codon alignments. All three nucleotide positions of qualifying codons were included. Eukaryotic average amino-acid identity (eukAAI) was calculated analogously from the corresponding protein alignments. Both measures were weighted by retained comparable sequence length rather than calculated as unweighted means of locus-specific identities.

SCOs showing strong synonymous-site saturation were excluded using a simplified Nei–Gojobori-style procedure with Jukes–Cantor correction (25, 26). Saturation warnings and locus-level identity outlier flags were retained as quality-control diagnostics without imposing additional exclusions. Uncertainty was assessed using 500 gene-level bootstrap replicates, from which bias-corrected and accelerated (BCa) 95% confidence intervals were calculated (27).

Species pairs were retained when at least one SCO passed all applicable filters and usable eukANI and eukAAI estimates were available. No additional minimum number of passing SCOs was imposed at the pair level. Pairwise estimates and quality-control information are provided in SI Appendix, Table S2.

### Taxonomic classification and balanced comparisons

Each interspecific species pair was assigned to its most specific applicable taxonomic comparison level: within genus, between genera, between families, between orders, between classes, between subphyla, or between phyla. These categories were mutually exclusive. Between-subphyla comparisons were specific to Chordata, whereas between-phyla comparisons involved different phyla within the operational invertebrate group. Protists contributed only within-genus comparisons.

The complete dataset comprised 16,412 unordered species-pair comparisons. To assess the influence of uneven taxonomic sampling, we performed a complementary balanced analysis in which species pairs representing the same underlying taxonomic contrast were averaged separately for eukANI and eukAAI, and each contrast contributed one observation irrespective of its number of constituent species pairs. The balanced dataset comprised 1,569 contrasts derived from 16,075 species-pair comparisons. The 337 chordate between-subphyla comparisons were excluded from this cross-group balanced analysis because no corresponding comparison level was represented in the other operational groups (SI Appendix, Fig. S1 and Table S4).

### Protist intrageneric divergence and overlap analysis

Intrageneric genomic identity was summarized across 324 unordered species-pair comparisons representing 13 protist genera (SI Appendix, Table S5). To quantify overlap with genomic divergence associated with higher taxonomic separation, protist estimates were compared with invertebrate reference distributions. Invertebrates were selected because they provided continuous representation across comparison levels from within genus to between phyla.

For each invertebrate comparison level, the proportion of protist intrageneric comparisons falling within the observed minimum-to-maximum eukANI or eukAAI interval was calculated. Sensitivity analyses repeated these calculations using the central 90% of each reference distribution, defined by its 5th and 95th percentiles (SI Appendix, Fig. S2 and Table S6). Overlap was calculated independently for each reference interval and did not imply formal taxonomic equivalence between protist genera and higher animal ranks.

### Concordance and marker-panel sensitivity

Concordance between eukANI and eukAAI was evaluated across all 16,412 primary species-pair estimates using Pearson correlation. Marker-panel sensitivity was evaluated using 1,011 matched unordered accession pairs for which estimates were available from both the broad-eukaryotic and primary SCO panels.

Agreement between marker panels was characterized using Pearson and Spearman correlations, Lin’s concordance correlation coefficient (28), mean absolute error, mean paired differences with 95% confidence intervals, and Bland–Altman limits of agreement (29). Panel differences were calculated as broad-eukaryotic minus primary-panel identity (SI Appendix, Table S7).

### Evolutionary divergence-time analysis

Evolutionary divergence-time analyses used 48 unique dated phylogenetic nodes representing genus (n = 10), order (n = 11), class (n = 17), and phylum (n = 10) levels, collectively supported by 5,530 species-pair comparisons. Divergence ages were obtained principally from TimeTree5 (30), supplemented with published studies for selected protist lineages (31–34). Mean eukANI and eukAAI were calculated for each node, yielding 48 node-level observations for regression analyses.

Associations between node-level genomic identity and log10-transformed divergence time were assessed separately by taxonomic level using ordinary least-squares regression with HC3 heteroskedasticity-consistent standard errors (35). P values from eight level-specific slope tests were adjusted using the Benjamini–Hochberg procedure (36). Differences among taxonomic levels were evaluated using interaction models and nested F tests. Analyses were repeated using node medians to assess sensitivity to within-node summarization. Supporting-pair counts were not treated as independent inferential sample sizes or used as regression weights (SI Appendix, Tables S8 and S9).

### Ecological context and statistical analyses

The 13 protist genera were assigned to four descriptive ecological categories based on published information (37–40): obligate or primarily parasitic, host-associated or mixed, free-living or opportunistic, and free-living. Genus-level genomic-identity distributions were summarized across these categories without formal tests of lifestyle effects (SI Appendix, Table S10).

Statistical analyses and visualization were performed using R v4.5.3 (41) and Python v3.11.14, including tidyverse (42) and ggplot2 (43). The custom Python analysis pipeline incorporated Biopython (44) and coordinated sequence validation, codon-aware alignment, SCO filtering, genomic-identity estimation, saturation assessment, and bootstrap resampling. eukANI was the primary genomic-identity measure, with eukAAI used as a complementary measure. Species pairs, balanced taxonomic contrasts, and dated phylogenetic nodes were treated as distinct analytical units.

## Results

### Genomic divergence at equivalent taxonomic ranks differs across eukaryotic groups

Across the complete dataset of 16,412 unordered species-pair comparisons, genomic identity generally decreased as comparisons extended across progressively broader taxonomic levels, but the magnitude of divergence associated with a given level differed substantially among major eukaryotic groups (Fig. 1; SI Appendix, Table S3). This pattern was particularly evident in Chordata and invertebrates, for which sampling spanned several successive taxonomic levels. In Chordata, mean eukANI decreased from 91.29% between families to 81.41% between orders, 65.34% between classes, and 55.01% between subphyla. Mean eukAAI showed a corresponding decline from 91.71% to 82.80%, 65.12%, and 50.65%, respectively. Between-subphyla comparisons thus extended the hierarchical pattern beyond class-level divergence.

**Fig. 1.**
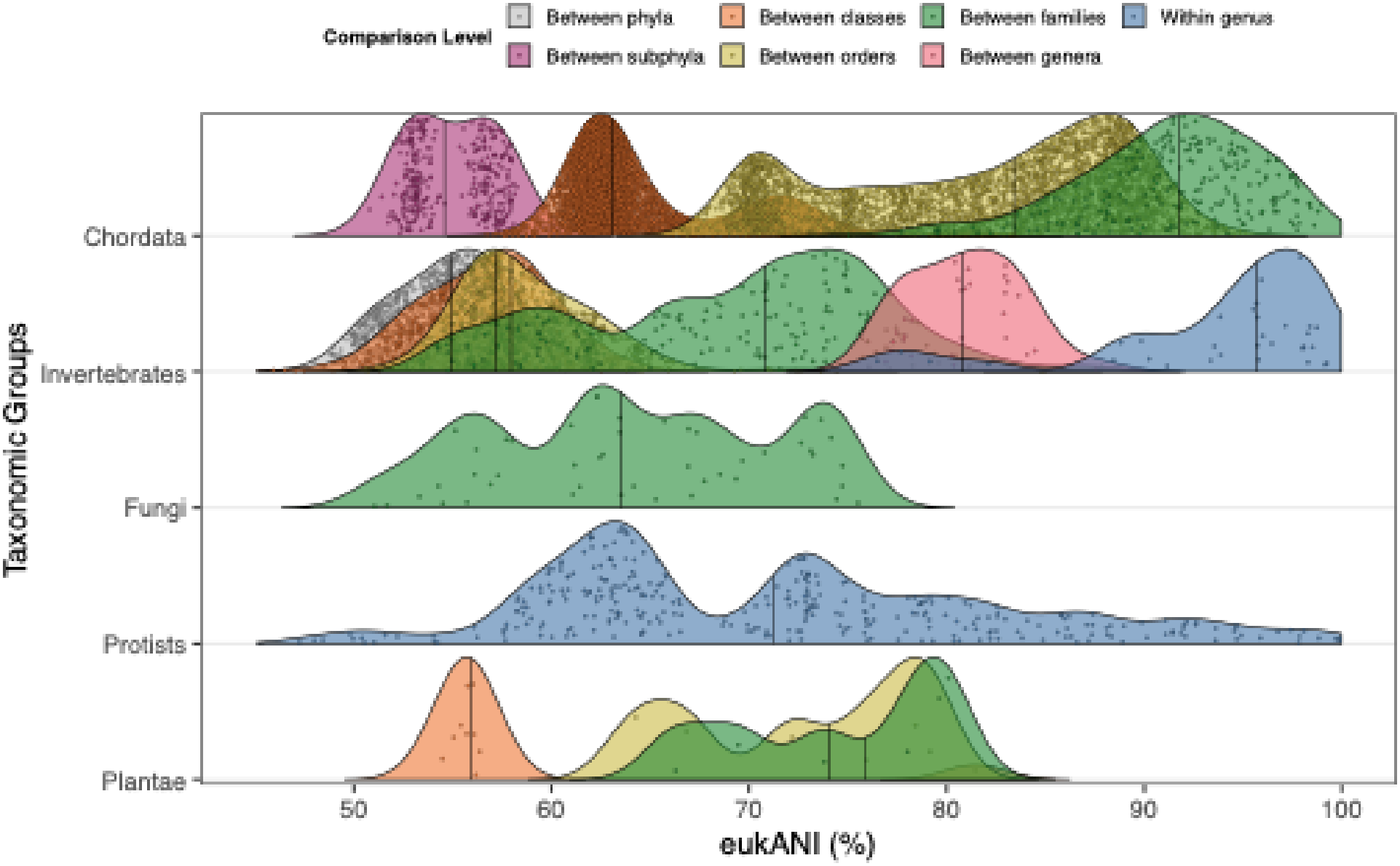
Genomic divergence associated with equivalent taxonomic ranks differs across major eukaryotic groups. Distributions of eukaryotic average nucleotide identity (eukANI) across 16,412 unordered species-pair comparisons from Chordata, invertebrates, fungi, protists, and plants. Comparisons are assigned to mutually exclusive taxonomic levels: within genus, between genera, families, orders, classes, subphyla, or phyla, as applicable. Density curves show eukANI distributions, points represent individual species pairs, and vertical lines indicate means. Between-subphyla comparisons occur only in Chordata, whereas between-phyla comparisons occur only among invertebrates. Protist comparisons comprise 324 intrageneric pairs across 13 genera.

Invertebrates exhibited a more complete progression across taxonomic comparison levels. Mean eukANI decreased from 93.35% within genera to 80.93% between genera, 69.16% between families, 58.89% between orders, 56.66% between classes, and 54.70% between phyla. Mean eukAAI similarly declined from 94.95% within genera to 84.69%, 71.53%, 57.07%, 53.61%, and 50.02%, respectively. Although adjacent higher-level categories overlapped substantially, particularly between orders, classes, and phyla, the overall progression indicated increasing genomic divergence with greater taxonomic separation rather than discrete genomic boundaries corresponding to individual ranks (Fig. 1).

Importantly, equivalent taxonomic comparison levels did not correspond to equivalent genomic identities across the sampled eukaryotic groups. For example, mean eukANI for between-family comparisons was 91.29% in Chordata, compared with 74.55% in Plantae, 69.16% in invertebrates, and 64.16% in Fungi. Between-order comparisons likewise averaged 81.41% in Chordata, 72.80% in Plantae, and 58.89% in invertebrates. Plantae followed the same broad hierarchical tendency, with mean eukANI declining from 74.55% between families and 72.80% between orders to 58.26% between classes, although sampling was comparatively limited. Fungal sampling was more restricted and did not show an analogous decline between the two represented levels: mean eukANI was 64.65% between genera and 64.16% between families, based on only 2 between-genus and 46 between-family species-pair comparisons, respectively. Given the very small number of fungal between-genus comparisons, this category was considered descriptive rather than evidence of a representative genus-level distribution. These observations reveal substantial lineage-specific differences in the genomic divergence encompassed by equivalent taxonomic labels.

Because raw pairwise distributions can be disproportionately influenced by densely sampled taxonomic contrasts, we repeated the analysis after averaging species-pair values within distinct taxonomic contrasts and giving each contrast equal weight (SI Appendix, Fig. S1 and Table S4). After excluding the 337 chordate between-subphyla comparisons from this cross-group balanced analysis, 16,075 eligible species-pair comparisons were represented by 1,569 distinct taxonomic contrasts. The principal patterns were retained. In Chordata, mean eukANI across balanced contrasts was 91.29% between families, 79.90% between orders, and 65.16% between classes. In invertebrates, the corresponding balanced means declined from 94.17% within genera to 81.31% between genera, 67.97% between families, 60.44% between orders, 56.28% between classes, and 53.18% between phyla. The persistence of these patterns after taxonomic balancing indicates that the pronounced differences among comparison levels and major eukaryotic groups were not solely consequences of unequal representation of species-rich taxonomic contrasts.

### Protist genera span genomic divergence observed at higher animal taxonomic levels

Protists differed strikingly from the animal patterns described above. Across the 79 sampled protist species, the 13 genera yielded 324 intrageneric species-pair comparisons spanning a broad range of genomic identities (Fig. 2; SI Appendix, Tables S5 and S6). Rather than clustering predominantly within the genomic-identity range observed for within-genus animal comparisons, many protist intrageneric comparisons extended into ranges associated with substantially deeper taxonomic separation. This pattern was not restricted to comparison with invertebrates: relative to the other sampled eukaryotic groups, intrageneric protist comparisons likewise extended into genomic-identity ranges associated with higher taxonomic comparison levels (Fig. 1). Invertebrates were selected for the quantitative overlap analysis because they provided the most complete representation across successive comparison levels, from within genus through between phyla.

**Fig. 2.**
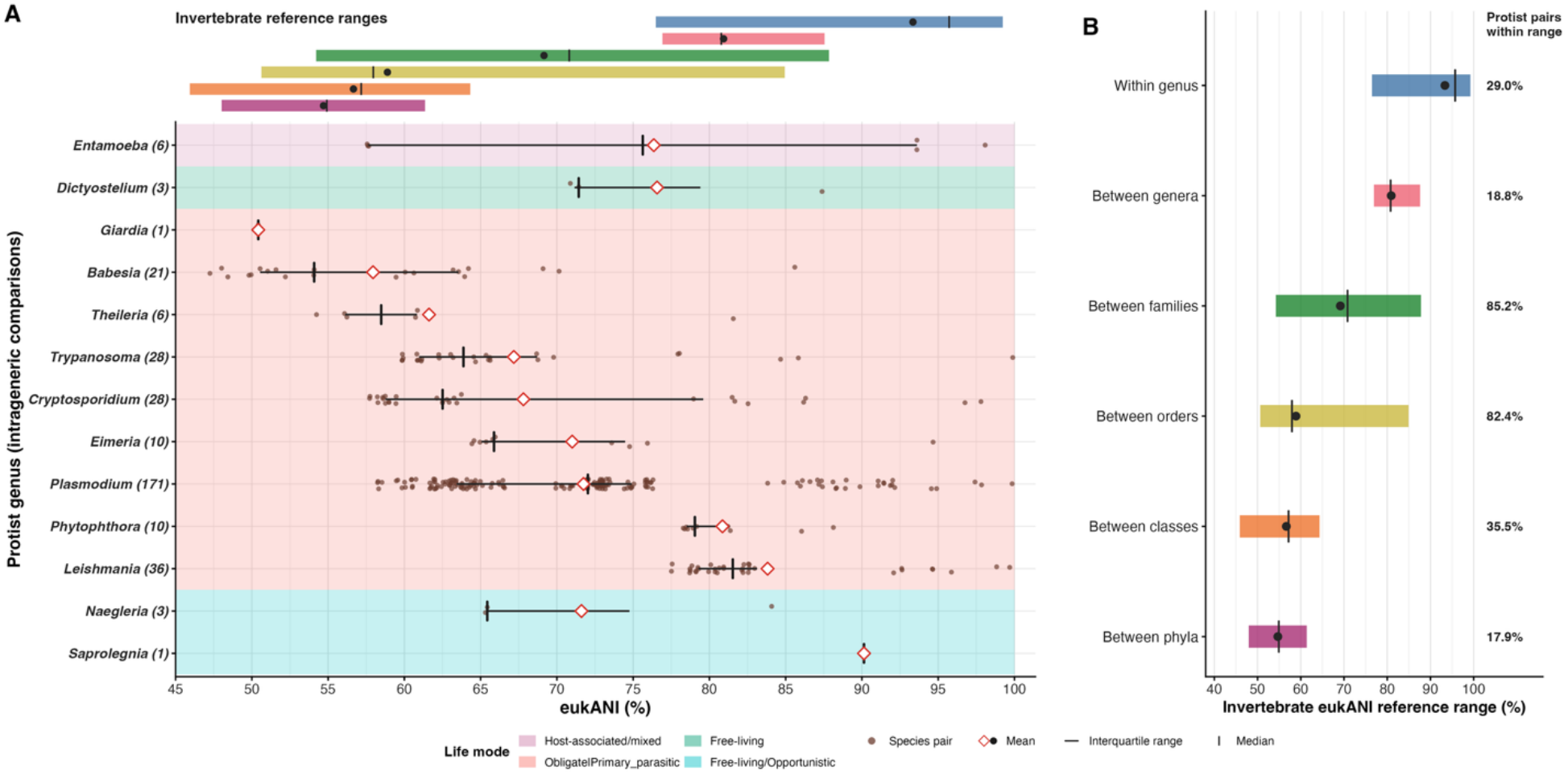
Protist genera encompass genomic divergence observed at higher taxonomic levels in invertebrates. (A) Intrageneric eukANI distributions for 324 species pairs across 13 protist genera. Points represent individual comparisons; numbers in parentheses indicate pair counts. Background shading identifies descriptive ecological lifestyle categories. Colored bars indicate the complete observed eukANI ranges of invertebrate comparison levels. (B) Observed eukANI ranges for each invertebrate comparison level and percentages of protist intrageneric pairs falling within each interval. Percentages are calculated independently and are not mutually exclusive. Colors correspond to comparison levels in Fig. 1. Invertebrates provide the reference because their sampled comparisons span the taxonomic hierarchy from within genus to between phyla.

Using the complete observed eukANI range of each invertebrate comparison level, 29.0% of protist intrageneric comparisons fell within the invertebrate within-genus range and 18.8% within the between-genera range. In contrast, 85.2% of protist comparisons overlapped the eukANI range observed between invertebrate families and 82.4% overlapped the between-orders range. Substantial overlap extended to deeper comparisons: 35.5% of protist intrageneric pairs fell within the between-classes range and 17.9% within the between-phyla range (Fig. 2). Thus, genomic divergence between species classified within the same protist genus frequently overlapped genomic-identity ranges observed between families and orders of invertebrates, with a subset extending into ranges observed between classes and different phyla. Because overlap was calculated independently for each reference interval, these percentages were not mutually exclusive and did not imply formal taxonomic equivalence.

Because complete minimum-to-maximum intervals can be influenced by extreme observations, we repeated the comparison using the central 90% of each invertebrate reference distribution. The extent of overlap decreased when reference intervals were restricted to their central 90%, but substantial overlap remained. For eukANI, 71.9% of protist intrageneric comparisons remained within the central-90% between-family interval, 32.4% within the between-order interval, 15.4% within the between-class interval, and 4.6% within the between-phyla interval (SI Appendix, Fig. S2A and Table S6). A similar pattern was recovered for eukAAI, with 73.5% of protist intrageneric comparisons falling within the central-90% between-family interval, 33.6% within the between-order interval, 23.8% within the between-class interval, and 7.4% within the between-phyla interval (SI Appendix, Fig. S2B and Table S6). The persistence of overlap after restricting the reference distributions, and its recovery using both nucleotide- and amino-acid-based measures, indicates that the correspondence between intrageneric protist divergence and higher-level invertebrate genomic distances was not restricted to the extreme values of the reference distributions.

The extent of intrageneric divergence also varied markedly among protist genera rather than being attributable to a single unusually divergent lineage (Fig. 2A; SI Appendix, Tables S5 and S10). Genera classified as obligate or primarily parasitic occurred across a broad portion of the observed eukANI distribution, while host-associated or mixed, free-living or opportunistic, and free-living genera also exhibited substantial intrageneric divergence. Thus, pronounced intrageneric genomic divergence was not confined exclusively to parasitic protists. However, the ecological composition of the dataset was uneven, with parasitic genera comparatively well represented because suitable annotated genomes were more readily available for these organisms. Accordingly, ecological lifestyle categories were treated descriptively rather than as groups for formal statistical comparison.

### eukANI and eukAAI estimates are highly concordant and robust to SCO-panel composition

Across the complete set of 16,412 primary pairwise comparisons, eukANI and eukAAI were strongly concordant (Fig. 3A). Genomic nucleotide- and amino-acid-identity estimates showed a Pearson correlation of r = 0.991, with comparisons from all five operational study groups following the same overall relationship. This close correspondence indicates that the broad patterns of genomic divergence observed across taxonomic levels were recovered at both the nucleotide and amino-acid levels.

**Fig. 3.**
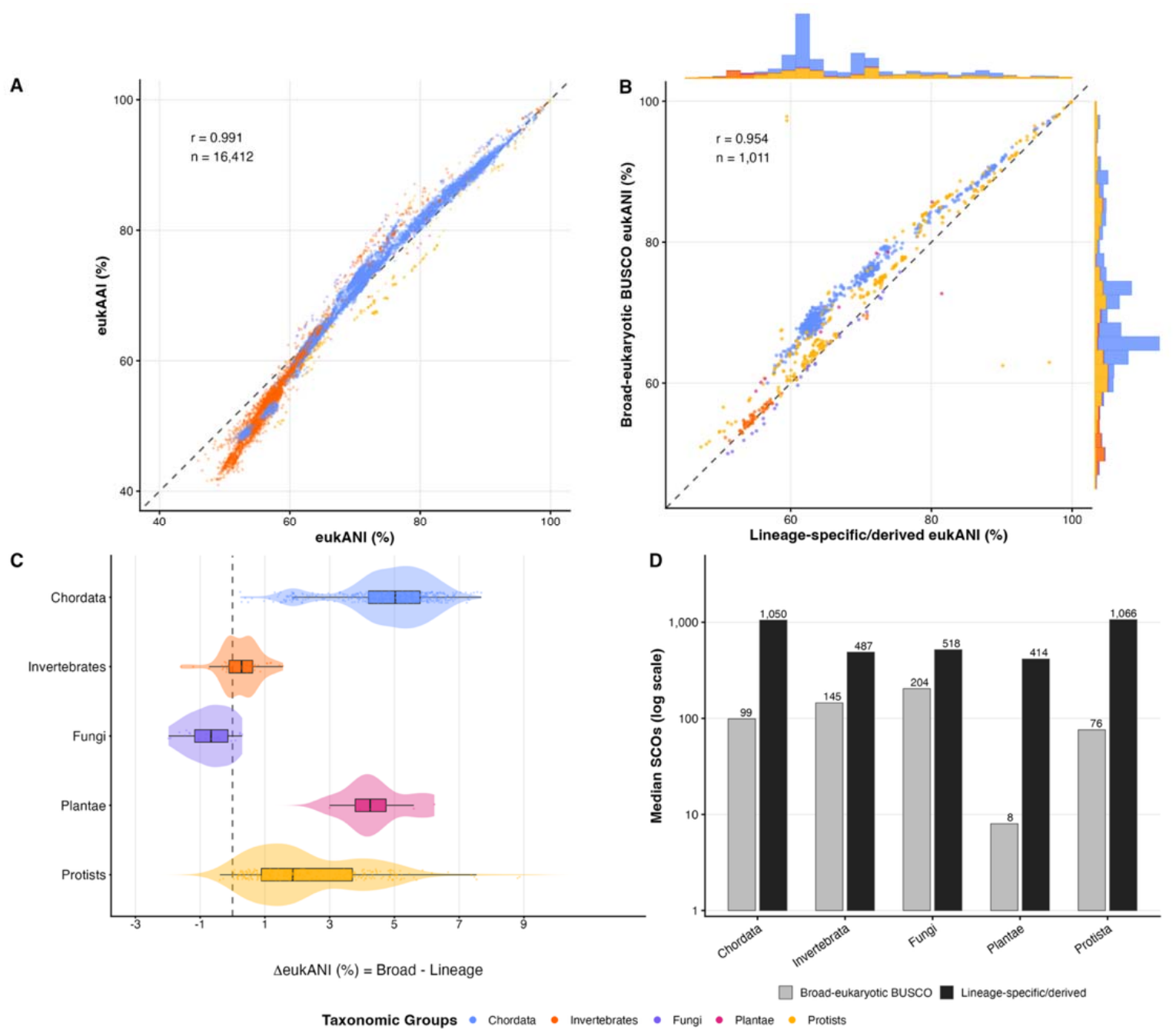
Concordance between eukANI and eukAAI and sensitivity to marker-panel composition. (A) Relationship between eukANI and eukAAI across 16,412 primary species-pair comparisons (Pearson *r* = 0.991). Points are colored by operational study group; the dashed line indicates the 1:1 relationship. (B) Comparison of eukANI estimates from the broad-eukaryotic BUSCO and primary lineage-specific or genus-derived panels for 1,011 matched species pairs (Pearson *r* = 0.954). Marginal histograms show the distributions of estimates from each panel; the dashed line indicates the 1:1 relationship. (C) Paired eukANI differences (broad-eukaryotic minus primary panel) by operational study group; the dashed vertical line indicates zero difference. (D) Median numbers of passing single-copy orthologs (SCOs) under each panel strategy by study group. The y axis is logarithmic; values above bars indicate medians.

We next evaluated whether genomic-identity estimates were sensitive to the SCO panel used for their calculation. For 1,011 species pairs with estimates available from both the primary lineage-specific or genus-derived SCO panel and the broad-eukaryotic eukaryota_odb10 panel, eukANI estimates obtained using the two marker sets were strongly correlated (Pearson r = 0.954; Fig. 3B; SI Appendix, Table S7). The matched comparisons included 595 chordate, 55 invertebrate, 28 fungal, 324 protist, and 9 plant pairs, providing representation across all five operational study groups.

Differences between broad-eukaryotic and primary-panel eukANI estimates varied among individual comparisons and study groups but were generally small relative to the overall range of genomic divergence represented in the dataset (Fig. 3C). Strong correspondence was retained despite substantial differences in the number of SCOs contributing to estimates from the two marker strategies. Median numbers of passing SCOs for the broad-eukaryotic versus primary panels were 99 versus 1,050 in Chordata, 145 versus 487 in invertebrates, 204 versus 518 in Fungi, 76 versus 1,066 in protists, and 8 versus 414 in Plantae, respectively (Fig. 3D; SI Appendix, Table S7). Thus, the broad-eukaryotic panel often provided substantially fewer markers, particularly in plants, while nevertheless producing eukANI estimates that closely tracked those obtained from the larger lineage-specific or genus-derived panels.

Together, these analyses demonstrate strong concordance between nucleotide- and amino-acid-based genomic-identity estimates and between estimates derived from different SCO panels. The consistency of these relationships across the sampled eukaryotic groups supports the robustness of the principal genomic-divergence patterns to the choice of identity metric and marker-panel composition.

### Genomic identity–divergence time relationships vary across taxonomic levels

To place genomic divergence within an evolutionary timescale, we analyzed 48 unique dated phylogenetic nodes distributed across the five operational study groups (Fig. 4; SI Appendix, Table S8), collectively supported by 5,530 unique species-pair comparisons. These comprised 10 genus-level, 11 order-level, 17 class-level, and 10 phylum-level nodes. Divergence times extended from relatively recent splits to ancient evolutionary events spanning hundreds of millions of years, providing broad temporal coverage across Chordata, invertebrates, Fungi, protists, and Plantae. Species-pair eukANI and eukAAI estimates were summarized within each dated node so that each evolutionary divergence event, rather than every underlying species pair, constituted the primary observational unit.

**Fig. 4.**
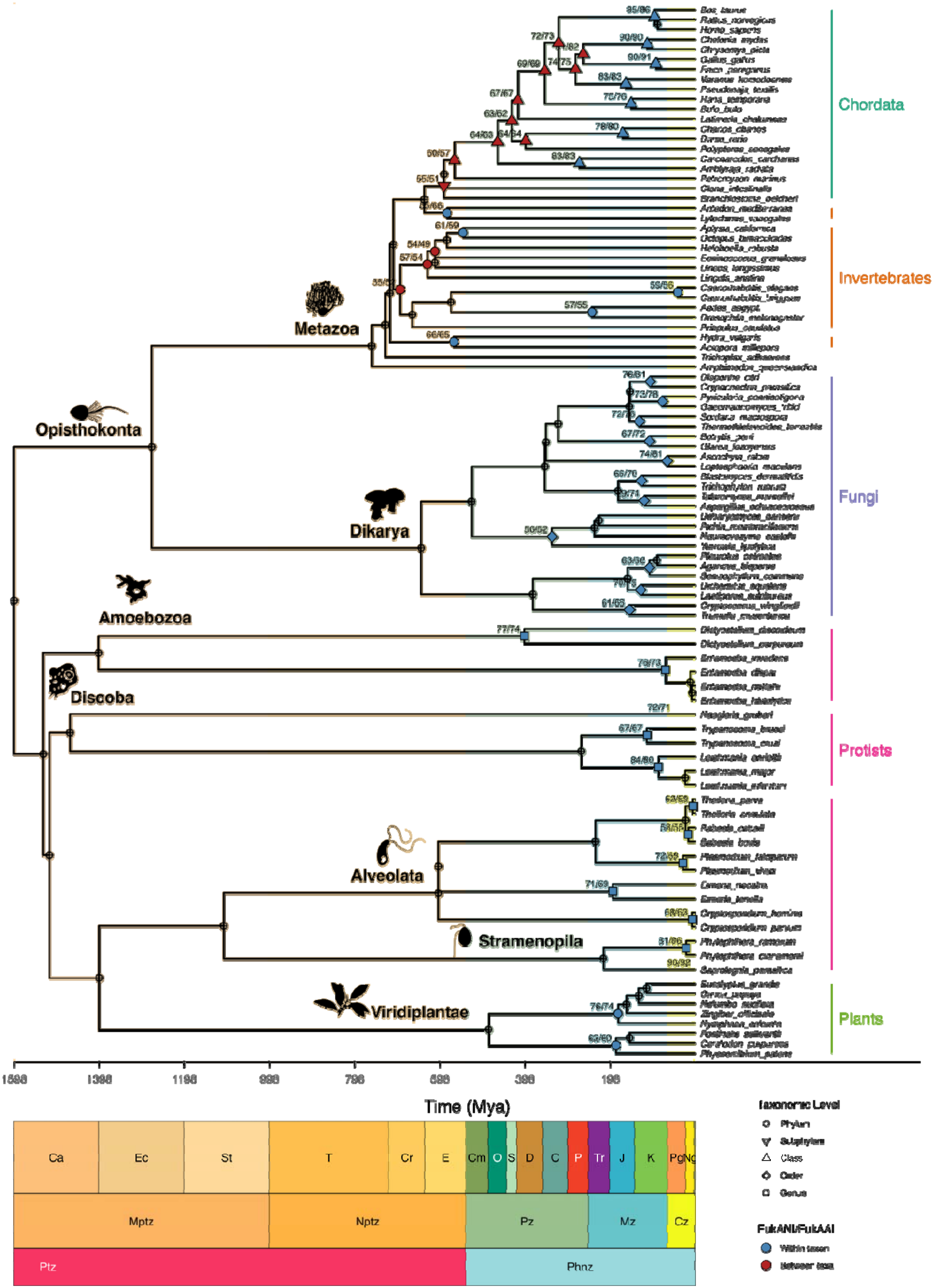
Genomic identity across dated evolutionary divergences in Eukaryota. Time-calibrated cladogram showing the phylogenetic placement and divergence ages of 48 dated nodes across the five operational study groups. Node labels indicate mean eukANI/eukAAI (%) calculated from supporting species pairs. Node shapes identify taxonomic levels (genus, order, class, or phylum), and colors distinguish within-taxon and between-taxa comparisons. Branch positions are scaled to millions of years before present; background shading indicates major geological intervals. Divergence ages were obtained primarily from TimeTree5 and supplemented with published estimates for selected protist lineages. The 48 nodes are supported by 5,530 unique species-pair comparisons. Node-level regression results are presented in SI Appendix, Fig. S3 and Table S9.

Across these dated nodes, genomic identity showed a clear temporal component, but the relationship between identity and divergence time depended strongly on taxonomic level (SI Appendix, Fig. S3 and Table S9). The clearest declines occurred among order- and class-level nodes. For mean node-level eukANI, identity decreased significantly with log10-transformed divergence time at the order level (slope = −26.33, P = 4.55 × 10□□, BH-adjusted q = 1.21 × 10□□) and class level (slope = −36.68, P = 4.95 × 10□□, q = 3.96 × 10□□). eukAAI showed the same pattern, with significant negative relationships at the order level (slope = −39.26, P = 0.00145, q = 0.00291) and class level (slope = −39.37, P = 1.75 × 10□□, q = 7.00 × 10□□).

In contrast, a statistically significant decline in genomic identity with divergence time was not detected at either the genus or phylum level. Genus-level nodes exhibited substantial variation in genomic identity across divergence times, whereas phylum-level comparisons remained highly divergent across a broad span of ancient evolutionary splits. Consequently, the relationship between elapsed evolutionary time and genomic identity could not be described by a single common trajectory across taxonomic levels. Consistent with this observation, the taxonomic level × log(divergence time) interaction was significant for both eukANI (F□,□□ = 18.70, P = 9.73 × 10□□) and eukAAI (F□,□□ = 18.01, P = 1.49 × 10□□; SI Appendix, Table S9).

The temporal patterns were also robust to the manner in which genomic identity was summarized within nodes. Repeating the analyses using median rather than mean node-level eukANI and eukAAI produced the same qualitative conclusions (SI Appendix, Table S9), indicating that the observed relationships were not driven solely by extreme species-pair estimates within individual nodes. Together, these analyses reveal a strong association between evolutionary time and genomic divergence at the sampled order and class levels, but a substantially more variable relationship at genus- and phylum-level divergences.

## Discussion

Genome-scale comparisons across major eukaryotic lineages reveal a striking disparity in the genomic divergence encompassed by established taxonomic ranks. Most notably, species classified within the same protist genus frequently exhibit genomic divergence overlapping that observed between animal families and orders, with some comparisons extending into ranges associated with classes and phyla. This pattern, recovered across nucleotide- and amino-acid-based identity measures and retained after accounting for unequal representation of taxonomic contrasts, reveals substantial evolutionary differentiation within recognized microbial-eukaryotic genera. More broadly, our findings demonstrate that equivalent taxonomic ranks can encompass profoundly different amounts of genomic divergence across Eukaryota, with implications for how biodiversity is compared and how taxonomic relatedness is interpreted in comparative biology.

The non-equivalence of taxonomic ranks has long been recognized in evolutionary biology, particularly through differences in the evolutionary ages of taxa assigned equivalent ranks (5–7). More recently, Hart et al. (12) demonstrated substantial variation in genomic divergence within and between closely related eukaryotic species, highlighting the absence of a universal genomic threshold for species boundaries. Our study extends these observations to the broader taxonomic hierarchy by quantifying genomic divergence across established ranks and major eukaryotic groups. The particularly deep divergence observed within protist genera reveals a dimension of microbial-eukaryotic diversity that may be obscured by conventional rank-based comparisons. Together, these findings distinguish taxonomic rank, evolutionary age, and genomic divergence as related but non-interchangeable dimensions of evolutionary history.

Genome-wide similarity provides an instructive precedent for adding quantitative information to classification. In bacteria and archaea, average nucleotide identity has become a widely used measure of genomic relatedness, with values near 95–96% corresponding broadly to established species boundaries (8, 9), while genome-based initiatives have incorporated quantitative evolutionary divergence into higher-level classification (10, 11). These approaches provide useful precedents rather than templates for transferring prokaryotic thresholds to eukaryotes.

Hart et al. recently showed that genome-wide sequence divergence does not map onto eukaryotic species status through a single universal boundary (12). Our study addresses a complementary question: how much genomic divergence is contained within the established hierarchy at and above the genus level, and do equivalent ranks carry comparable genomic depth across major eukaryotic groups? eukANI and eukAAI are therefore used here as continuous comparative measures rather than thresholds for redefining eukaryotic taxa.

Across the sampled lineages, genomic identity generally decreased with increasing taxonomic separation, as expected from a nested evolutionary hierarchy, but the genomic intervals associated with equivalent ranks differed markedly among groups (Fig. 1). Importantly, this result persisted when the complete pairwise dataset was converted to a balanced framework in which densely sampled taxonomic contrasts no longer contributed disproportionately (SI Appendix, Fig. S1 and Table S4). The complete and balanced analyses therefore converge on the same conclusion: equivalent rank labels occupy different regions of genomic-divergence space across the sampled eukaryotic groups.

Protists provide the most striking expression of this disparity. Across 13 genera and 324 intrageneric species-pair comparisons, species retained within the same protist genus frequently exhibited genomic divergence falling within ranges observed between substantially higher taxonomic levels elsewhere in the dataset (Fig. 2). Invertebrates provided the most complete hierarchical reference series for quantifying this overlap, although the broader cross-eukaryotic comparison shows that pronounced protist intrageneric divergence is not confined to that reference framework. Even after restricting the invertebrate distributions to their central 90%, 71.9% of protist intrageneric eukANI comparisons overlapped the between-family interval and 32.4% overlapped the between-order interval, with subsets extending into the corresponding class- and phylum-level ranges (SI Appendix, Fig. S2A). eukAAI reproduced the pattern, with 73.5% overlapping the between-family interval, 33.6% the between-order interval, 23.8% the between-class interval, and 7.4% the between-phyla interval (SI Appendix, Fig. S2B and Table S6). Thus, deep genomic divergence within recognized protist genera is recovered with both measures, persists after excluding the tails of the reference distributions, and occurs across multiple genera rather than being attributable to a few extreme comparisons.

These overlaps do not imply that a protist genus is taxonomically equivalent to an animal family, order, class, or phylum. Taxonomic ranks incorporate phylogenetic, morphological, ecological, historical, and nomenclatural information that cannot be reduced to a single genomic statistic. Rather, the result demonstrates how profoundly the genomic depth contained within the same named rank can differ among eukaryotic lineages. Extreme intrageneric eukANI or eukAAI divergence can identify lineages in which apparently close taxonomic proximity encompasses unexpectedly deep sequence divergence, making such taxa useful candidates for further integrative investigation and, where supported by independent phylogenetic, morphological, or biological evidence, potential taxonomic reassessment.

Several features of microbial-eukaryotic biology and taxonomic history could contribute to this pattern. Protist systematics has long confronted morphological conservation and convergence, phenotypic plasticity, complex life cycles, and high levels of genetic differentiation that may not correspond readily to diagnostic morphology (13, 14). Molecular and phylogenomic studies have consequently revealed evolutionary relationships and diversity that were difficult to recognize from morphology alone (1–4, 13). Environmental sequencing has further uncovered extensive previously unrecognized microbial-eukaryotic diversity (15, 16). Broad intrageneric genomic divergence may therefore persist, in part, where historically defined genus boundaries encompass evolutionary diversity that was incompletely resolved when those taxa were established or last comprehensively revised. This remains a plausible explanation for part of the observed pattern rather than a mechanism directly tested here.

Uneven genomic sampling may compound this historical effect. Available eukaryotic genomes remain strongly phylogenetically biased, with multicellular eukaryotes and their parasites disproportionately represented relative to much of microbial-eukaryotic diversity (18). Large-scale transcriptomic initiatives, environmental sequencing, and single-cell approaches have substantially expanded access to previously neglected microbial lineages (17, 19, 45), yet major phylogenetic gaps remain. A recent global long-read environmental DNA survey reported 25 deep protist lineages proposed at the phylum level, many lacking genomic representatives (46). These proposed lineages illustrate the extent of evolutionary diversity that may remain unrepresented in genome-based comparative analyses. Deep intrageneric divergence is therefore particularly notable in our sample of 79 protist species from 13 genera. As genomic sampling expands across free-living, uncultivated, and phylogenetically underrepresented microbial eukaryotes, it may reveal additional evolutionary depth within recognized taxa.

Lifestyle does not provide a simple explanation for the protist pattern. Although the current dataset is weighted toward obligate or primarily parasitic genera, substantial intrageneric divergence also occurs among host-associated or mixed, free-living or opportunistic, and free-living lineages (Fig. 2A; SI Appendix, Tables S5 and S10). These observations establish that deep intrageneric genomic divergence is not exclusive to parasitic lineages, while broader sampling across ecological categories will be needed to determine whether lifestyle systematically influences its magnitude.

The divergence-time analysis adds a second dimension to the non-equivalence of taxonomic ranks. Genomic identity declined significantly with divergence time among the sampled order- and class-level nodes, whereas significant relationships were not detected at the genus and phylum levels. Moreover, the relationship between divergence time and genomic identity differed significantly among taxonomic levels for both eukANI and eukAAI (Fig. 4; SI Appendix, Fig. S3 and Tables S8 and S9). Together with previous demonstrations that taxa assigned the same rank can differ substantially in evolutionary age (5–7), these results reveal an important three-way distinction: taxonomic rank, divergence time, and genomic divergence are related but not interchangeable dimensions of evolutionary history. Equivalent ranks need not represent equivalent ages or encompass equivalent genomic distances, and similar amounts of elapsed evolutionary time need not correspond to the same retained sequence identity across lineages and taxonomic levels.

Several evolutionary processes may contribute to this heterogeneity. Rates of molecular evolution vary substantially among lineages and can covary with population dynamics, life-history characteristics, and other biological attributes (47, 48). At greater evolutionary depths, multiple substitutions and long-term functional constraint can further alter the relationship between elapsed time and observed sequence identity. Our analysis excluded SCOs showing strong synonymous-site saturation, reducing one potential source of distortion, yet the relationship between elapsed time and retained coding-sequence identity remained dependent on taxonomic context. Differences in molecular evolutionary rate, selective constraint, diversification history, and the historical construction of taxonomic boundaries may all contribute. Disentangling these effects will require broader sampling and explicit comparative models, but the present results demonstrate that neither taxonomic rank nor divergence time alone provides a universal proxy for accumulated genomic divergence.

The consistency of the signal across molecular measures and ortholog panels strengthens the comparative framework. eukANI and eukAAI were highly concordant across the 16,412 primary species-pair comparisons (*r* = 0.991), and eukANI estimates from the primary and broad-eukaryotic SCO panels were likewise strongly correlated across 1,011 matched comparisons (*r* = 0.954) (Fig. 3; SI Appendix, Table S7). Marker availability nevertheless varied among lineages, with some broad-panel comparisons, particularly in plants, supported by relatively few passing SCOs. Moreover, eukANI and eukAAI quantify sequence identity specifically across shared single-copy orthologous coding regions. They do not capture other dimensions of genome evolution, including lineage-specific gene gain and loss, repetitive-sequence turnover, transposable-element dynamics, chromosome rearrangements, or genome-size change. They therefore provide a conserved and broadly comparable dimension of genomic evolution rather than a complete measure of genomic difference.

The non-equivalence of genomic divergence among taxonomic ranks has practical consequences for comparative and applied biology. Taxonomic proximity is routinely used to select representative organisms and to judge how readily observations from one species may extend to another, yet the genomic distance represented by the same nominal relationship can differ greatly among eukaryotic lineages. This consideration may be particularly important for microbial eukaryotes, for which molecular identification frequently depends on a limited set of marker loci and the phylogenetic breadth and taxonomic quality of reference databases (14, 17, 49). Where congeners are separated by unexpectedly deep genomic divergence, diagnostic markers or reference sequences developed from a few representatives may not capture the full diversity of the genus, and molecular targets characterized in one species may not be uniformly conserved across its congeners. For pathogenic taxa, this provides a rationale for evaluating target conservation and lineage diversity when developing or interpreting molecular diagnostics and potential therapeutic targets (50). eukANI and eukAAI do not themselves predict phenotype, pathogenicity, diagnostic performance, or therapeutic susceptibility; rather, they quantify the evolutionary sequence distance across which such biological and biomedical extrapolations are being made.

The same principle extends to environmental identification and biodiversity assessment. Environmental sequence analyses depend strongly on the phylogenetic breadth and taxonomic accuracy of reference databases, which remain incomplete for many microbial-eukaryotic groups (17, 45, 49, 51). If a recognized genus contains substantially greater sequence diversity than its categorical name suggests, a small number of reference genomes or marker sequences may represent only a fraction of its evolutionary breadth, potentially reducing the completeness or resolution of taxonomic assignment and interpretation of environmental or host-associated sequence data. More broadly, equal numbers of named species, genera, or higher taxa across lineages do not necessarily represent equal amounts of underlying evolutionary or genomic diversity. Genome-scale measures can therefore complement conventional richness and taxonomic information by revealing evolutionary differentiation that counts of rank-equivalent taxa alone may obscure.

These findings do not argue for replacing conventional taxonomy with genomic-identity thresholds. Modern eukaryotic classification integrates phylogeny, morphology, ecology, life history, and other biological evidence, whereas eukANI and eukAAI quantify one complementary dimension of evolutionary differentiation. We therefore do not propose universal eukANI or eukAAI cutoffs for genus, family, order, or any other eukaryotic rank. Instead, genome-scale identity provides a quantitative framework for identifying lineages in which taxonomic proximity and genomic proximity are unusually discordant and for prioritizing such cases for integrative biological and taxonomic investigation.

The scope of this analysis is necessarily shaped by the genomic resources currently available. The 443 species represent purposeful comparative sampling rather than proportional coverage of eukaryotic diversity, and genomic representation remains particularly uneven among microbial eukaryotes (18). Fungi and plants provide fewer hierarchical comparisons than animals, while the 13 protist genera reflect lineages for which suitable annotated genomes are available and are weighted toward parasitic taxa. Divergence-time analyses were similarly restricted to 48 nodes for which suitable age estimates and genomic comparisons could be assembled, and published divergence-time estimates themselves carry uncertainty. These constraints limit the breadth over which the magnitude of rank-associated heterogeneity can currently be generalized. Within the taxa sampled here, however, the principal comparative pattern was consistent across complete and balanced analyses, nucleotide and amino-acid measures, and alternative SCO panels. Expanding eukaryotic genome resources should allow this framework to be tested across increasingly diverse and currently underrepresented branches of the tree.

Taken together, our results reveal a fundamental distinction between the categorical hierarchy of biological classification and the continuous nature of genome evolution. Genus, family, order, class, and phylum remain indispensable biological labels, but they are not calibrated units of genomic distance. This distinction is especially striking among protists, in which species classified within the same genus repeatedly span genomic-identity ranges associated with substantially higher taxonomic separation in animals. The divergence-time analysis further shows that taxonomic rank, evolutionary age, and genomic divergence provide related but distinct information about evolutionary history. eukANI and eukAAI provide a common quantitative axis for measuring this genomic dimension without replacing the phylogenetic and biological information embodied in taxonomy. As genomic representation expands across currently undersampled branches of Eukaryota, this framework can reveal not only previously unrecognized diversity but also the evolutionary depth contained within familiar taxonomic names.

## Acknowledgments

This work was supported by the National Science Foundation (NSF; EiR Award No. 2401946) and the Simons Foundation (Simons Fellow Award SFA-23-5), awarded to Y.I.T.

## Author Contributions

Y.I.T. conceived and designed the study, conducted preliminary analyses, and wrote the manuscript. C.J.M.R. contributed to data analysis and drafted portions of the Methods and Results sections. Y.Z. and P.P. contributed to data analysis. All authors reviewed and approved the final manuscript.

## Data, Materials, and Software Availability

Genome assemblies analyzed in this study are publicly available through their original repositories, with accession numbers and taxonomic assignments provided in SI Appendix, Table S1. Pairwise genomic-identity estimates and associated quality-control information are provided in SI Appendix, Table S2. Additional supporting analyses are provided in the SI Appendix.

The custom Python pipeline used for sequence validation, codon-aware alignment, single-copy ortholog filtering, genomic-identity estimation, saturation assessment, and bootstrap resampling is available for review at https://drive.google.com/file/d/1O4V9mdLbtytS88HoXksPdVV8jS9ZX5BV/view?usp=sharing. The version used to generate the reported results will be deposited in a publicly accessible, versioned repository with a persistent DOI before publication.

## References

1. Adl, S. M. et al. The revised classification of eukaryotes. J. Eukaryot. Microbiol. 59, 429–493 (2012).

2. Adl, S. M. et al. Revisions to the classification, nomenclature, and diversity of eukaryotes. J. Eukaryot. Microbiol. 66, 4–119 (2019).

3. Burki, F. The eukaryotic tree of life from a global phylogenomic perspective. Cold Spring Harb. Perspect. Biol. 6, a016147 (2014).

4. Burki, F., Roger, A. J., Brown, M. W. & Simpson, A. G. B. The new tree of eukaryotes. Trends Ecol. Evol. 35, 43–55 (2020).

5. Avise, J. C. & Johns, G. C. Proposal for a standardized temporal scheme of biological classification for extant species. Proc. Natl Acad. Sci. USA 96, 7358–7363 (1999).

6. Avise, J. C. & Liu, J.-X. On the temporal inconsistencies of Linnean taxonomic ranks. Biol. J. Linn. Soc. 102, 707–714 (2011).

7. Kraichak, E. et al. A temporal banding approach for consistent taxonomic ranking above the species level. Sci. Rep. 7, 2297 (2017).

8. Richter, M. & Rosselló-Móra, R. Shifting the genomic gold standard for the prokaryotic species definition. Proc. Natl Acad. Sci. USA 106, 19126–19131 (2009).

9. Jain, C., Rodriguez-R, L. M., Phillippy, A. M., Konstantinidis, K. T. & Aluru, S. High throughput ANI analysis of 90K prokaryotic genomes reveals clear species boundaries. Nat. Commun. 9, 5114 (2018).

10. Parks, D. H. et al. A standardized bacterial taxonomy based on genome phylogeny substantially revises the tree of life. Nat. Biotechnol. 36, 996–1004 (2018).

11. Parks, D. H. et al. A complete domain-to-species taxonomy for Bacteria and Archaea. Nat. Biotechnol. 38, 1079–1086 (2020).

12. Hart, R., Moran, N. A. & Ochman, H. Genomic divergence across the tree of life. Proc. Natl Acad. Sci. USA 122, e2319389122 (2025).

13. Boenigk, J., Ereshefsky, M., Hoef-Emden, K., Mallet, J. & Bass, D. Concepts in protistology: species definitions and boundaries. Eur. J. Protistol. 48, 96–102 (2012).

14. Caron, D. A. et al. Defining DNA-based operational taxonomic units for microbial-eukaryote ecology. Appl. Environ. Microbiol. 75, 5797–5808 (2009). 10.1128/AEM.00298-09.

15. del Campo, J. & Ruiz-Trillo, I. Environmental survey meta-analysis reveals hidden diversity among unicellular opisthokonts. Mol. Biol. Evol. 30, 802–805 (2013).

16. de Vargas, C. et al. Eukaryotic plankton diversity in the sunlit ocean. Science 348, 1261605 (2015).

17. del Campo, J. et al. EukRef: phylogenetic curation of ribosomal RNA to enhance understanding of eukaryotic diversity and distribution. PLoS Biol. 16, e2005849 (2018).

18. del Campo, J., Sieracki, M. E., Molestina, R., Keeling, P. J., Massana, R. & Ruiz-Trillo, I. The others: our biased perspective of eukaryotic genomes. Trends Ecol. Evol. 29, 252–259 (2014).

19. Keeling, P. J. et al. The Marine Microbial Eukaryote Transcriptome Sequencing Project (MMETSP): illuminating the functional diversity of eukaryotic life in the oceans through transcriptome sequencing. PLoS Biol. 12, e1001889 (2014).

20. Sayers, E. W., et al. GenBank. Nucleic Acids Res. 47, D94–D99 (2019).

21. Schoch, C. L. et al. NCBI Taxonomy: a comprehensive update on curation, resources and tools. Database 2020, baaa062 (2020).

22. Manni, M., Berkeley, M. R., Seppey, M., Simão, F. A. & Zdobnov, E. M. BUSCO update: novel and streamlined workflows along with broader and deeper phylogenetic coverage for scoring of eukaryotic, prokaryotic, and viral genomes. Mol. Biol. Evol. 38, 4647–4654 (2021).

23. Emms, D. M. & Kelly, S. OrthoFinder: phylogenetic orthology inference for comparative genomics. Genome Biol. 20, 238 (2019).

24. Ranwez, V., Douzery, E. J. P., Cambon, C., Chantret, N. & Delsuc, F. MACSE v2: toolkit for the alignment of coding sequences accounting for frameshifts and stop codons. Mol. Biol. Evol. 35, 2582–2584 (2018).

25. Nei, M. & Gojobori, T. Simple methods for estimating the numbers of synonymous and nonsynonymous nucleotide substitutions. Mol. Biol. Evol. 3, 418–426 (1986).

26. Jukes, T. H. & Cantor, C. R. Evolution of protein molecules. In Mammalian Protein Metabolism (ed. Munro, H. N.) 21–132 (Academic Press, 1969).

27. Efron, B. Better bootstrap confidence intervals. J. Am. Stat. Assoc. 82, 171–185 (1987).

28. Lin, L. I. A concordance correlation coefficient to evaluate reproducibility. Biometrics 45, 255–268 (1989).

29. Bland, J. M. & Altman, D. G. Statistical methods for assessing agreement between two methods of clinical measurement. Lancet 1, 307–310 (1986).

30. Kumar, S. et al. TimeTree 5: an expanded resource for species divergence times. Mol. Biol. Evol. 39, msac174 (2022).

31. Garcia-R, J. C. & Hayman, D. T. S. Origin of a major infectious disease in vertebrates: the timing of Cryptosporidium evolution and its hosts. Parasitology 143, 1683–1690 (2016). 10.1017/S0031182016001323.

32. Sucgang, R., et al. Comparative genomics of the social amoebae Dictyostelium discoideum and Dictyostelium purpureum. Genome Biol. 12, R20 (2011). 10.1186/gb-2011-12-2-r20.

33. Zhang, K. et al. Chromosome-level genome assembly of *Eimeria tenella* at the single-oocyst level. BMC Genomics 26, 257 (2025). 10.1186/s12864-025-11423-1.

34. Romero, M., Cerritos, R. & Ximenez, C. Horizontal gene transfers from bacteria to Entamoeba complex: a strategy for dating events along species divergence. J. Parasitol. Res. 2016, 3241027 (2016). 10.1155/2016/3241027.

35. MacKinnon, J. G. & White, H. Some heteroskedasticity-consistent covariance matrix estimators with improved finite sample properties. J. Econometrics 29, 305–325 (1985).

36. Benjamini, Y. & Hochberg, Y. Controlling the false discovery rate: a practical and powerful approach to multiple testing. J. R. Stat. Soc. Series B 57, 289–300 (1995).

37. Weedall, G. D. & Hall, N. Sexual reproduction and genetic exchange in parasitic protists. Parasitology 142, S120–S127 (2015). 10.1017/S0031182014001693.

38. Swapna, L. S. & Parkinson, J. Genomics of apicomplexan parasites. Crit. Rev. Biochem. Mol. Biol. 52, 254–273 (2017). 10.1080/10409238.2017.1290043.

39. Samba-Louaka, A., Delafont, V., Rodier, M.-H., Cateau, E. & Héchard, Y. Free-living amoebae and squatters in the wild: ecological and molecular features. FEMS Microbiol. Rev. 43, 415–434 (2019). 10.1093/femsre/fuz011.

40. Derevnina, L. et al. Emerging oomycete threats to plants and animals. Philos. Trans. R. Soc. B 371, 20150459 (2016). 10.1098/rstb.2015.0459.

41. R Core Team. R: A Language and Environment for Statistical Computing. R Foundation for Statistical Computing, Vienna, Austria (2026). https://www.R-project.org/

42. Wickham, H. et al. Welcome to the tidyverse. J. Open Source Softw. 4, 1686 (2019). 10.21105/joss.01686.

43. Wickham, H. ggplot2: Elegant Graphics for Data Analysis. Springer-Verlag, New York (2016). 10.1007/978-3-319-24277-4

44. Cock, P. J. A. et al. Biopython: freely available Python tools for computational molecular biology and bioinformatics. Bioinformatics 25, 1422–1423 (2009).

45. Vaulot, D. et al. metaPR²: a database of eukaryotic 18S rRNA metabarcodes with an emphasis on protists. Mol. Ecol. Resour. 22, 3188–3201 (2022).

46. Tedersoo, L. et al. Discovering 25 novel phyla that fill gaps in the eukaryotic tree of life. bioRxiv (2026). 10.64898/2026.08.28.747736. Preprint.

47. Bromham, L. Why do species vary in their rate of molecular evolution? Biol. Lett. 5, 401–404 (2009).

48. Bromham, L. The genome as a life-history character: why rate of molecular evolution varies between mammal species. Philos. Trans. R. Soc. B Biol. Sci. 366, 2503–2513 (2011).

49. Guillou, L. et al. The Protist Ribosomal Reference database (PR²): a catalog of unicellular eukaryote small-subunit rRNA sequences with curated taxonomy. Nucleic Acids Res. 41, D597–D604 (2013).

50. Searls, D. B. Pharmacophylogenomics: genes, evolution and drug targets. Nat. Rev. Drug Discov. 2, 613–623 (2003). 10.1038/nrd1152.

51. Keck, F., Couton, M. & Altermatt, F. Navigating the seven challenges of taxonomic reference databases in metabarcoding analyses. Mol. Ecol. Resour. 23, 742–755 (2023). 10.1111/1755-0998.13746.

